# CLASP-seq combinatorially profiles TCR cross-reactivity to peptide-HLA ligands at scale

**DOI:** 10.64898/2026.12.08.772412

**Authors:** Tim A. Rand, Ramit Bharanikumar, Melissa Englund, Isabel Nocedal, Reva Rasane, Ali Davariashtiyani, Jason Perera, Aly A. Khan

**Affiliations:** Biohub, Chicago, IL 60642, USA; Department of Pathology, University of Chicago, Chicago, IL 60637, USA

**Author notes:** To whom correspondence should be addressed: Aly A. Khan.

## Abstract

T cell receptor (TCR) cross-reactivity enables broad immune function but can also drive immunotherapy toxicity and autoimmune pathology. Resolving cross-reactive specificities at scale remains a major translational bottleneck. Cross-Linked Antigen Synapse Profiling by Sequencing (CLASP-seq) screens pooled TCR and peptide-HLA cell libraries without soluble multimers. Long-read sequencing of chemically stabilized doublets formed in bulk links both full-length TCR chains to the peptide and its presenting HLA allotype. Doublet recovery correlated with independently measured CD69 induction across 50 reference pairs (Spearman ρ = 0.84) and distinguished reference-positive from reference-negative pairs for two viral epitopes. The affinity-enhanced MART-1 receptor A24B17 recognized more peptide variants than its parent MEL5, consistent with increased HLA contacts. Screening nearly 10,000 candidate TCR-ligand pairs per allotype in HLA-B27-associated disease identified a *Klebsiella* peptide that activated separate reporters for two synovial TCRs outside the canonical TRAV21/TRBV9 family. CLASP-seq enables off-target ligand prioritization, antigen discovery and modeling of cross-reactivity.

## Introduction

The number of potential peptide antigens far exceeds the number of distinct T cell receptors (TCRs) in an individual human repertoire. Broad immune coverage therefore depends on cross-reactivity, the ability of individual TCRs to recognize multiple peptides presented by human leukocyte antigen (HLA) molecules^1,2^. Whether cross-reactivity protects the host or damages healthy tissue depends in part on which ligands a receptor recognizes. In cancer immunotherapy, an affinity-enhanced TCR directed against MAGE-A3 also recognized a titin-derived peptide in cardiac muscle, resulting in fatal cardiac toxicity^3^. In ankylosing spondylitis, patient-derived TCRs recognize both microbial and self-peptides presented by HLA-B*27:05^4^. Understanding the consequences of TCR cross-reactivity requires determining which peptide-HLA ligands individual receptors recognize and how these recognition profiles vary across receptors.

TCR specificity can be approached from either side of the receptor-ligand interface. Peptide-HLA tetramers and encoded multimers identify T cells that bind defined ligands, but each new ligand requires its own multimer reagent^5–11^. Conversely, a soluble TCR can select ligands from millions of yeast-displayed peptide-HLA variants, but each additional receptor requires a new soluble probe^2,12^. Screening receptor and ligand libraries simultaneously enables the systematic comparison of antigen recognition across TCRs, revealing shared and divergent recognition profiles^13^. However, scaling such screens requires efficient library preparation, detection of receptor-ligand recognition and recovery of both molecular identities.

Functional screens detect antigen recognition through cellular responses, but identifying the responding TCRs within mixed receptor pools can require iterative deconvolution^14–19^. Other approaches preserve the association between receptor and ligand identities during pooled screening. Yeast-based approaches identify interacting pairs on yeast surfaces^20,21^, whereas viral particle-based approaches such as RAPTR and ENTER-seq link ligand and receptor identities in mammalian cells^22–25^. Compartmentalized functional assays maintain the association between candidate partners during T cell activation^26–28^. For example, LINC-seq links peptide and TCR β-chain complementarity-determining region 3 (CDR3β) sequences to a functional readout within individual compartments^27^. These approaches enable multiplexed screening but differ in their requirements for library preparation, interaction detection and sequence recovery.

Cell-cell conjugates provide an alternative means of linking receptors and ligands without compartmentalizing candidate partners before they interact. When independently prepared libraries of T cells and antigen-presenting cells interact in bulk, the physical association between the two cells permits the joint recovery of their molecular identities^29,30^. For example, DoubletSeeker exploited this principle to recover paired peptide and TCR CDR3β sequences in library-on-library screening^31^. However, using a separate PCR well for each doublet limits the number of pairs that can be decoded in parallel. Furthermore, recovery of CDR3β alone leaves the paired α chain and germline-encoded β-chain CDR1 and CDR2 unresolved, which also contribute to peptide-HLA recognition^32^.

Here we introduce Cross-Linked Antigen Synapse Profiling by Sequencing (CLASP-seq), which links paired TCRα and TCRβ sequences to peptide-HLA ligands by barcoding cell conjugates in parallel. TCR and peptide-HLA cell libraries are generated independently from pooled plasmid constructs, allowing TCRs of unknown specificity to be screened against existing ligand panels spanning multiple HLA allotypes. Following bulk interaction, cell conjugates are chemically stabilized with a membrane-impermeant crosslinker and isolated in a single conventional flow cytometry sort. Droplet-based single-cell barcoding on a commercial platform assigns a shared barcode to transcripts from both cells within each crosslinked pair. Targeted long-read sequencing then jointly resolves the peptide, the presenting HLA allotype and the full-length paired TCR α and β chains, including all six CDRs. The same TCR pool can therefore be screened against different ligand panels, and the same ligand panel can be used to screen different TCR pools.

We show that CLASP-seq doublet recovery correlates with independently measured T cell activation across 50 reference TCR-peptide-HLA pairs, some with known structures or binding affinities, and distinguishes the ligand recognition profiles of the affinity-enhanced TCR A24B17 and its parental receptor MEL5. Screening TCRs from patients with ankylosing spondylitis or acute anterior uveitis identified a Klebsiella-derived peptide that induced CD69 in reporter cells expressing AS28 or AS39, two related synovial TCRs outside the canonical TRAV21/TRBV9 family. By linking full-length paired TCR sequences to peptide and HLA identity, CLASP-seq enables systematic comparison of TCR recognition profiles, providing a framework for identifying potential off-target ligands and investigating antigen specificity in cancer, infection and autoimmunity.

## Results

### CLASP-seq links full-length paired TCR sequences to peptide-HLA ligands

CLASP-seq identifies receptor-ligand pairs from physical contacts between T cells and antigen-presenting cells (APCs). We used pooled lentiviral libraries to express paired TCR α and β chains in CD8-positive, FAS-knockout Jurkat cells lacking endogenous TCRs. HLA-negative K562 cells were similarly modified to display peptides linked to β2-microglobulin and an HLA class I heavy chain (Fig. 1A). Low-multiplicity transduction enables expression of one TCR or one peptide-HLA construct in most transduced cells. We then cocultured the independently prepared cell libraries in bulk and stabilized cell contacts with the short, membrane-impermeant crosslinker bis(sulfosuccinimidyl) suberate (BS3). To test whether BS3 preferentially increased the frequency of HLA-matched doublets, we measured doublet frequency by flow cytometry for Jurkat cells expressing the HLA-matched MART-1 receptor DMF5, the HLA-mismatched receptor PK1 or no TCR, each mixed with K562 cells displaying 35 peptides on HLA-A*02:01 (Fig. 1B). Doublets with DMF5 rose from 3.92% before crosslinking to 5.90% after 20 min, while doublets with HLA-mismatched PK1 and TCR-knockout cells remained at or below 0.21% at both time points. This pattern suggests that CLASP-seq enriches doublets formed through cognate TCR-pMHC recognition, with little background from nonspecific cell contacts.

**Figure 1.**
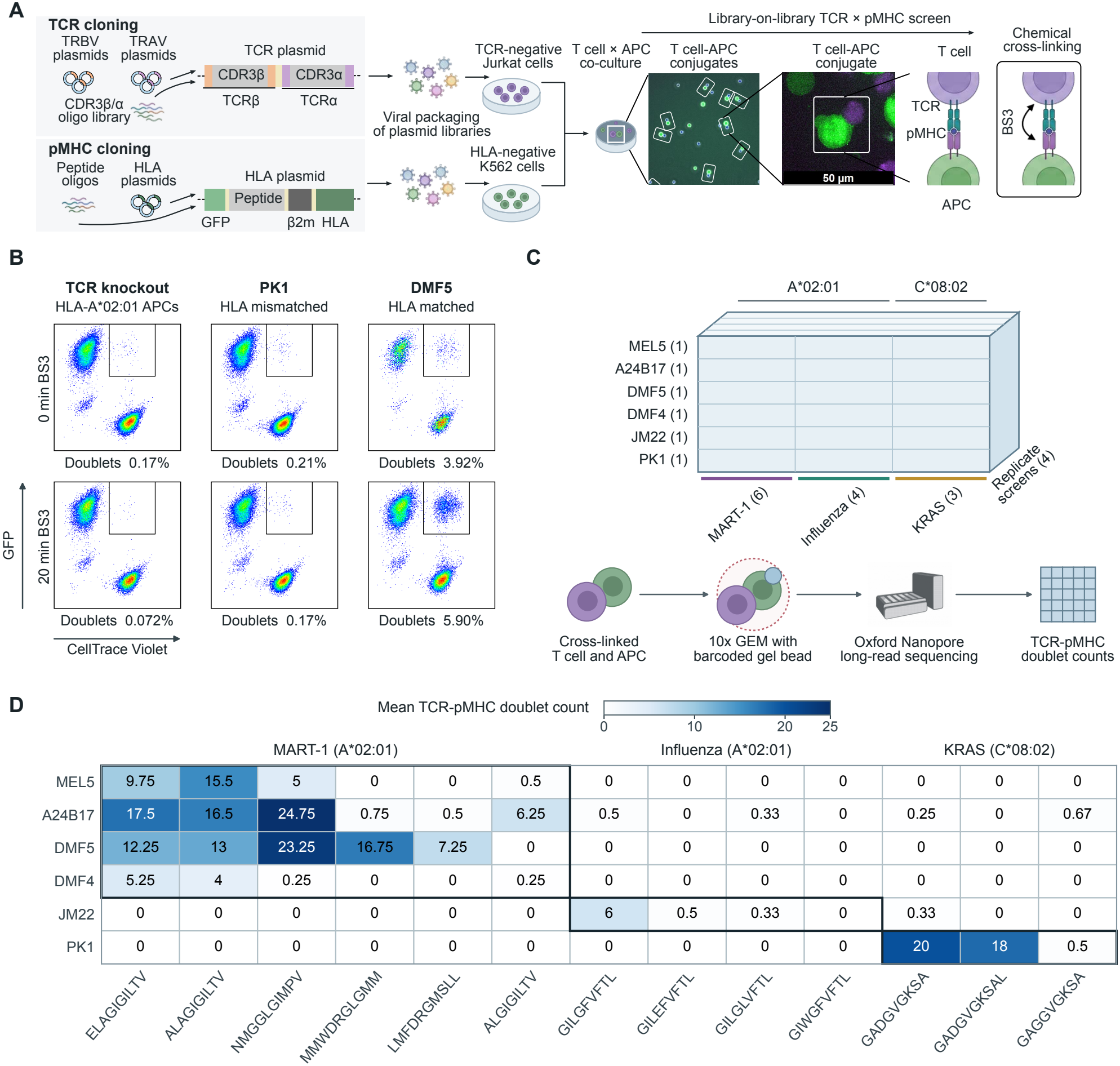
CLASP-seq links full-length paired TCR sequences to peptide-HLA ligands in cell conjugates. (A) Jurkat cells expressing paired TCR α and β chains encounter K562 antigen-presenting cells (APCs) displaying encoded peptide-HLA ligands in bulk coculture. The inset shows a representative T cell-APC conjugate pair (scale bar, 50 µm). Bis(sulfosuccinimidyl) suberate (BS3) crosslinking stabilizes cell contacts before sorting. (B) Plots compare HLA-A*02:01 APCs (GFP+) with TCR-knockout, HLA-mismatched PK1 or HLA-matched DMF5 Jurkat cells (stained with CellTrace Violet) before (0 min) and after (20 min of) crosslinking. Percentages refer to the same outlined doublet gate in all six plots. (C) Six reference TCRs were screened against six MART-1-associated and four influenza ligands on HLA-A*02:01 and three KRAS ligands on HLA-C*08:02. 10x droplet barcoding and targeted long-read sequencing are used to assign both TCR chains, the peptide and the HLA to each matched doublet. (D) Mean doublets recovered per pair. Of the 78 pairs, 36 were measured in four screens, 28 across three, and 14 across two screens. Outlines group receptors and ligands by expected specificity based on literature references.

We isolated T cell-APC conjugates in a single flow sort as doublets containing a CellTrace Violet-positive Jurkat cell and a GFP-positive K562 cell. We then loaded the sorted doublets onto a 10x Genomics Chromium instrument, where transcripts from the two cells received a shared droplet barcode. In a modified 10x 3′ workflow, we amplified the barcoded cDNA with primers specific to the TCR and peptide-HLA vectors. Oxford Nanopore long-read sequencing linked both full-length TCR chains to the peptide and presenting HLA. Each droplet barcode assigned to both partners counted as one recovered doublet for that pair (Fig. 1C). Separate input samples were used to measure receptor and ligand abundance in each library before coculture.

We assembled a reference panel of six TCRs and 13 peptide-HLA ligands on HLA-A*02:01 and HLA-C*08:02, spanning pathogen, neoantigen and self-antigen specificities. Affinity values in the reference dataset ranged from 0.6 nM to 3 mM across 14 pairs. To provide a common benchmark across screens, we spiked controls from this panel into all four CLASP-seq screens, with each of the 78 pairs represented in two to four screens (Fig. 1C,D). Recovery followed the receptors’ published specificities. All four MART-1 receptors yielded doublets with the anchor-modified decamer ELAGIGILTV (means of 5.25 to 17.5), and both MEL5 and DMF5 also yielded doublets with the sequence-divergent ligand NMGGLGIMPV. For the influenza receptor JM22, mean recovery fell from six doublets with GILGFVFTL to 0.5 and 0.33 with two single-residue variants. The KRAS receptor PK1 (TCR9d in ref.^33^) averaged 20 doublets with the G12D nonamer on HLA-C*08:02 and 0.5 with its wild-type counterpart, distinguishing peptides that differ by a single residue. PK1 also averaged 18 doublets with the G12D decamer. None of the 12 pairings of JM22 or PK1 with the six MART-1-associated ligands yielded a doublet in any screen in which the pair was represented, supporting selective recovery in this panel.

### CLASP-seq doublet recovery correlates with T cell activation and binding affinity

To test whether doublet counts reflect functional recognition, we measured activation through an independent assay. We scored CD69 induction in Jurkat cells after 16 to 18 h of coculture for 50 of the 78 reference pairs (Fig. 2A,B). Mean recovery correlated with the percentage of CD69-positive cells (Spearman ρ = 0.84, Supplementary Fig. 1). All 12 pairs that strongly activated at least 80% of cells averaged five or more doublets (median 14.5), and 27 of the 29 pairs that scored negative for CD69 induction yielded none. Median recovery for the nine moderate pairs (Supplementary Fig. 2) was 0.5 (Fig. 2C).

**Figure 2.**
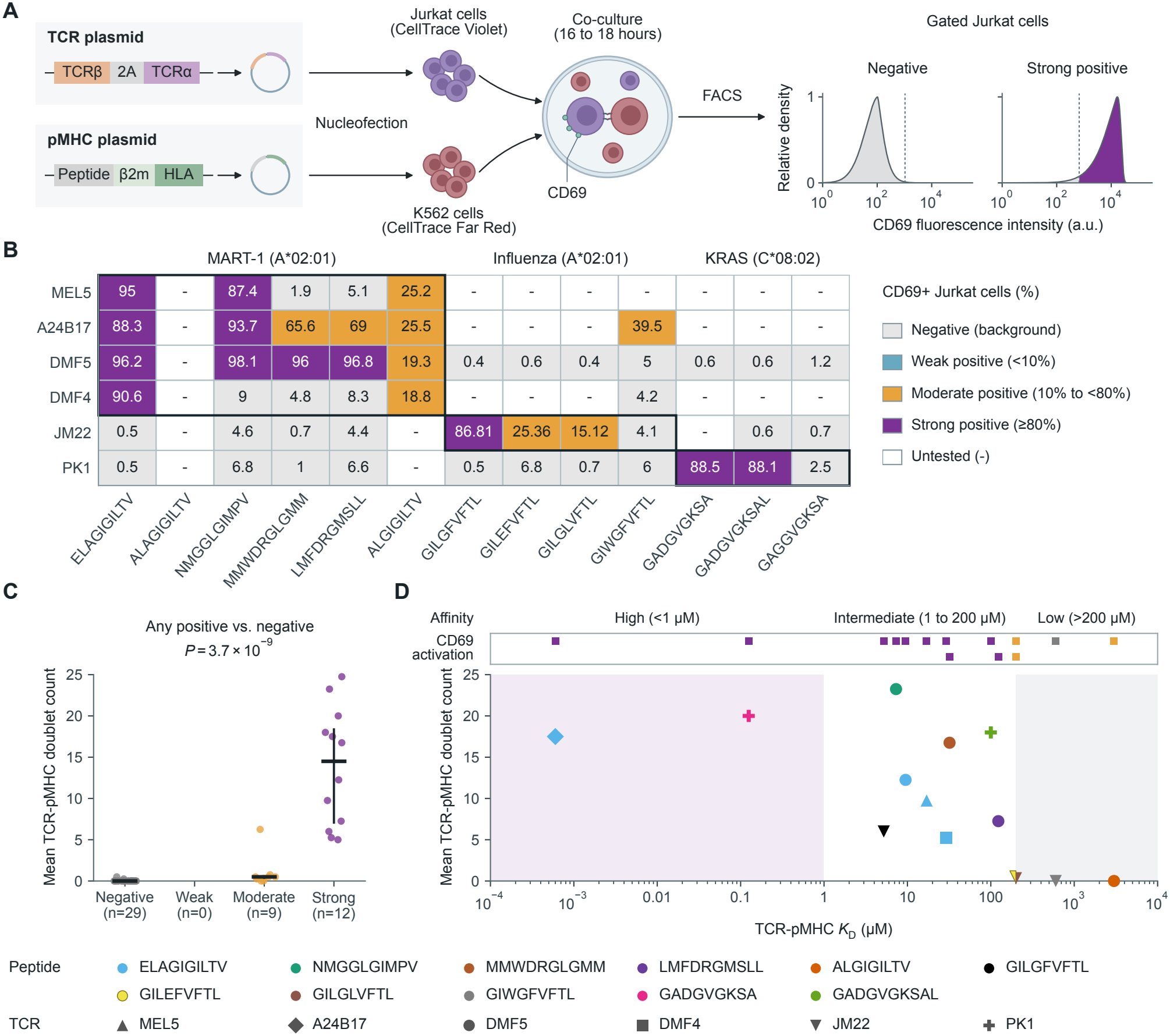
CLASP-seq results are validated by the T cell CD69 activation assay, and doublet recovery correlates with binding affinity. (A) CD69 cell surface presence was measured by flow cytometry on gated Jurkat cells after 16 to 18 h of pairwise coculture between a population of single peptide-HLA-expressing K562 cells and a population of single TCR-expressing Jurkat cells. Schematic fluorescence profiles illustrate the CD69 gating strategy. (B) Percentage of CD69-positive Jurkat cells for 50 of the 78 reference pairs. Dashes mark untested pairs. (C) Each point shows mean CLASP-seq doublet recovery for one pair. Pairs were scored as negative (background, n = 29), weak positive (<10% CD69-positive cells, n = 0), moderate positive (10% to <80%, n = 9) or strong positive (≥80%, n = 12). Horizontal bars show medians and vertical bars span the interquartile range. The P value compares all positive pairs with negative pairs (two-sided Mann-Whitney U test, P = 3.7 × 10⁻⁹). (D) Mean recovery versus dissociation constant (*K*_D_). Color identifies peptide, shape identifies TCR and strip color indicates CD69 class. CLASP-seq recovery correlated inversely with the plotted *K*_D_ values (14 pairs, Spearman ρ = −0.75, two-sided within-TCR permutation test, P = 0.0021).

For the 14 reference pairs with affinity data, the plotted dissociation constants (*K*_D_) ranged from 0.6 nM to 3 mM (Fig. 2D). Most natural TCRs bind peptide-MHC ligands with dissociation constants of roughly 1 to 100 µM^2,34^, so this panel spans affinities above and below that range. Higher binding affinity (lower *K*_D_) was associated with greater mean doublet recovery (Spearman ρ = −0.75, two-sided within-TCR permutation test, P = 0.0021). For DMF5, the plotted *K*_D_ values increased from 9.5 µM for ELAGIGILTV to 123 µM for LMFDRGMSLL and 3 mM for ALGIGILTV, while mean recovery fell from 12.25 to 7.25 to zero doublets. These peptides induced CD69 in 96.2%, 96.8% and 19.3% of DMF5 cells, respectively. For the first two ligands, mean recovery differed 1.7-fold even though both induced CD69 in more than 96% of cells. Across the reference panel, greater doublet recovery was associated with higher binding affinity and stronger T cell activation.

### CLASP-seq captures differences in alternative ligand binding profiles of MART-1 receptors

TCR affinity enhancement can introduce unpredictable off-target cross-reactivity, a barrier to safe adoptive cell therapy^3^. To determine which alternative ligands are shared by receptors with the same primary target, we tested four TCRs that recognize the MART-1 decamer, including MEL5 and its affinity-enhanced derivative A24B17, against 15 peptides presented by HLA-A*02:01 (Fig. 3A,B). MEL5 and DMF5 use the same α-chain V gene, TRAV12-2, but differ in CDR3α and CDR3β, and DMF4 uses TRAV35^32,35^. Both MEL5 and DMF5 paired with the alternative ligand NMGGLGIMPV, and the peptide induced CD69 in both cell lines.

**Figure 3.**
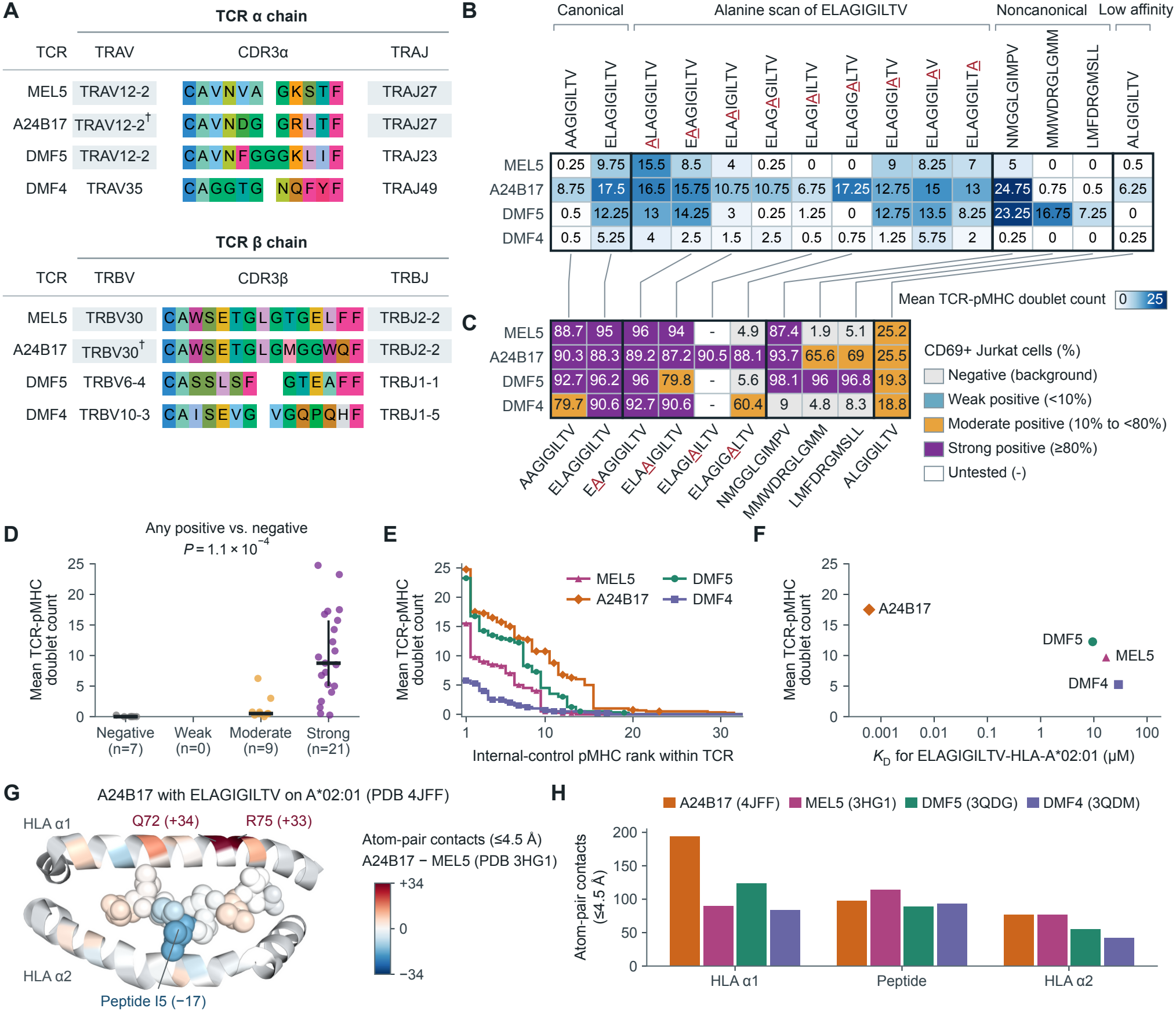
MART-1 binding receptors differ in their responses to peptide variation. (A) Aligned CDR3α/β sequences and V/J gene usage for four MART-1 TCRs. Gray shading marks shared V/J genes. Daggers (†) mark the engineered TRAV12-2 and TRBV30 segments of A24B17. (B) Mean doublet counts across four screens for 15 peptides on HLA-A*02:01. Red letters mark single-alanine substitutions in ELAGIGILTV. (C) Percentage of CD69-positive Jurkat cells for the indicated pairs in validation testing. Lines connect corresponding peptides in B and C. Dashes mark untested pairs. (D) Mean doublet recovery for 37 pairs scored as negative (n = 7), weak positive (n = 0), moderate positive (n = 9) or strong positive (n = 21), as in Fig. 2C. Horizontal bars show medians and vertical bars span the interquartile range. The P value compares all positive pairs with negative pairs (two-sided Mann-Whitney U test, P = 1.1 × 10⁻⁴). (E) Mean doublet recovery count for 107 control peptide-HLA ligands, ranked within each TCR. Symbols mark recovered panel B ligands. Recovery was zero beyond rank 31. (F) Mean doublet count versus published dissociation constant (*K*_D_) for ELAGIGILTV-HLA-A*02:01 paired with each listed TCR. (G) Differences in TCR contacts per ligand residue for A24B17 relative to MEL5. Red indicates gains in A24B17 and blue indicates losses. (H) TCR contacts with HLA α1, peptide and HLA α2 in each structure. Contacts in G and H are heavy-atom pairs within 4.5 Å.

The two receptors diverged, however, on two other ligands, MMWDRGLGMM and LMFDRGMSLL^36^, which yielded mean doublet counts of 16.75 and 7.25 with DMF5 and zero with MEL5. Both peptides induced CD69 in more than 95% of DMF5 cells and fewer than 6% of MEL5 cells (Fig. 3B,C). MEL5 and DMF5 thus shared a primary antigen and an α-chain V gene but differed in which alternative ligands they recognized.

We next compared MEL5 with its affinity-enhanced derivative A24B17. A24B17 was recovered with all nine single-alanine variants of ELAGIGILTV in each of four screens. MEL5 was recovered with seven of the nine variants and with lower mean recovery for each variant. Mean recovery was higher for A24B17 for all nine variants. Notably, replacing Ile7 with alanine yielded 17.25 mean doublets and 88.1% CD69-positive cells with A24B17, compared with zero doublets and 4.9% CD69-positive cells with MEL5. A24B17 retained this response despite binding the variant far more weakly than the parent decamer (*K*_D_ = 31 µM versus 0.6 nM)^37^. LMFDRGMSLL induced CD69 in 69.0% of A24B17 cells and 5.1% of MEL5 cells, with mean recovery of 0.5 and zero, respectively (Fig. 3B,C). Across the 37 pairs tested for CD69, CD69-positive pairs yielded more doublets than CD69-negative pairs (Fig. 3D).

This breadth of cross-reactivity was not confined to the alanine-scan variants of the MART-1 peptide. Among the 37 HLA-A*02:01 ligands in the ranked control panel (Fig. 3E), 15 averaged at least two doublets with A24B17, compared with nine for MEL5, 12 for DMF5 and six for DMF4. Recovery also extended beyond the MART-1 system. A24B17 paired with the influenza peptide GILGFVFTL at a mean of 0.5 doublets, while MEL5 yielded none (Fig. 1D). The GILGFVFTL-HLA-A*02:01 dextramer stained 10.7% of A24B17 cells and 3.6% of MEL5 cells, compared with 1.3% of no-TCR cells and 78.8% of JM22 cells (Supplementary Fig. 3).

To examine the structural basis of this cross-reactivity, we compared MEL5 and A24B17 in complex with their shared MART-1 ligand^35,37^. A24B17 binds this ligand with approximately 30,000-fold higher affinity, while mean recovery increased from 9.75 to 17.5 doublets (Fig. 3F). TCR-HLA heavy-atom contacts within 4.5 Å increased from 167 for MEL5 to 271 for A24B17, while TCR-peptide contacts fell from 114 to 98. The entire gain was in HLA α1 (90 to 194 contacts), with 77 contacts to α2 in both structures (Fig. 3G,H). The largest gains were at Gln72 and Arg75, which are residues conserved across the 107 common HLA-A, HLA-B and HLA-C allotypes examined (Supplementary Fig. 4). A24B17 was also the only MART-1 receptor recovered with KRAS ligands on HLA-C*08:02, with mean counts below one doublet per pair (Fig. 1D). Thus, broader peptide recovery for A24B17 accompanied a shift in contacts toward HLA on the shared reference ligand.

### CLASP-seq distinguishes viral specificities and pooled doublet recovery varies with receptor input abundance

We next evaluated CLASP-seq in a larger receptor pool consisting of the TCRvdb benchmark^13^. We used TCRAFT^23^ to reconstruct TCRs associated with either the SARS-CoV-2 peptide YLQPRTFLL or the Epstein-Barr virus peptide GLCTLVAML and screened both receptor sets against both peptides on HLA-A*02:01. Among receptors represented by more than five input T cells in at least one screen, TCRvdb provided independent functional labels for 163 YLQPRTFLL pairs and 69 GLCTLVAML pairs (Fig. 4A). Mean doublet counts distinguished reference-positive from reference-negative pairs for both epitopes (Fig. 4C). The area under the receiver operating characteristic curve (AUROC) was 0.808 for YLQPRTFLL (95% CI, 0.737 to 0.873) and 0.717 for GLCTLVAML (95% CI, 0.605 to 0.825) (Fig. 4B).

**Figure 4.**
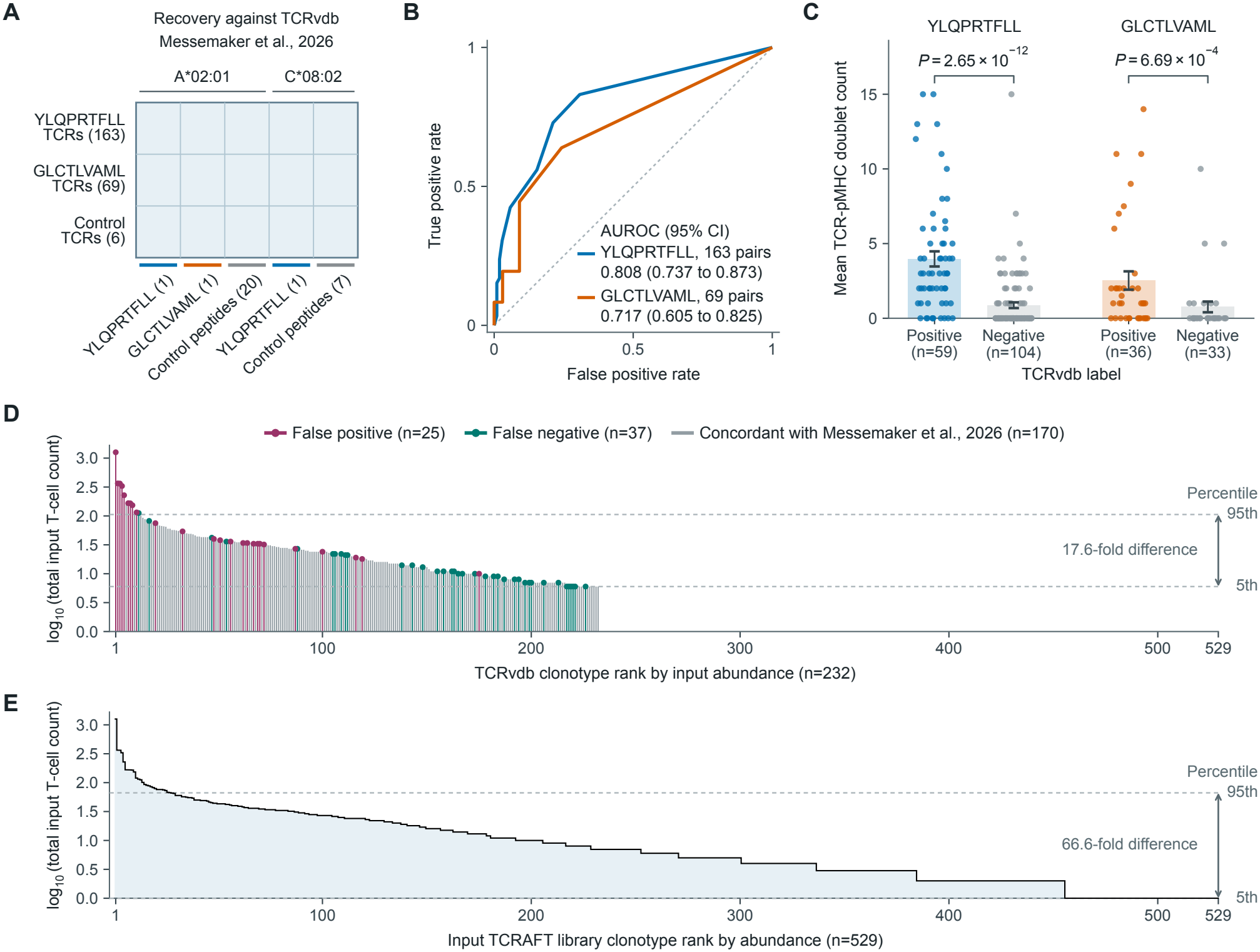
Doublet recovery reproduces published specificity calls and is sensitive to receptor input abundance. (A) TCRs reconstructed by TCRAFT^23^ were screened against the SARS-CoV-2 peptide YLQPRTFLL and the Epstein-Barr virus peptide GLCTLVAML on HLA-A*02:01. The benchmark included 163 and 69 receptor-peptide pairs, respectively, with functional labels in TCRvdb^13^ and more than five input Jurkat cells in at least one screen. (B) Receiver operating characteristic curves compare doublet recovery with TCRvdb labels. Scores are counts from one eligible screen for 226 pairs and two-screen means for six pairs. Areas under the curves are shown with 95% confidence intervals from 4,000 bootstrap samples within each epitope. (C) Each point represents one receptor-peptide pair. Bars show group means and error bars show one standard error of the mean. Brackets show unadjusted P values from two-sided Mann-Whitney U tests within each epitope. (D) The 232 TCRAFT-reconstructed clonotypes are ranked by Jurkat cell counts summed across both preselection samples. Dashed lines mark the 5th and 95th percentiles. At a cutoff of ≥2 mean doublets, 25 calls were false positives, 37 were false negatives and 170 agreed with TCRvdb. (E) Input ranks for all 529 observed clonotypes, including controls.

Surprisingly, sixteen receptors in the benchmark, eight in the YLQPRTFLL set and eight in the GLCTLVAML set, averaged at least two doublets with the other peptide. We tested six receptors from the full screen individually after recovering them with both peptides. One scored weakly CD69-positive for both peptides (4.4% with YLQPRTFLL and 3.9% with GLCTLVAML, compared with 0.84% in the no-TCR control). Because doublet recovery measures stabilized cell-cell contacts, we postulate that binding without CD69 induction may arise from non-canonical docking angles or absent catch bonds^38–40^.

Where the assay disagreed with the TCRvdb functional labels, we found that input skew in the library was associated with false-positive and false-negative calls. Across the 529 clonotypes observed in the two inputs, including the controls, summed cell counts differed 66.6-fold between the 95th and 5th percentiles (Fig. 4E). The original TCRAFT study reported a 42-fold spread in clonotype frequency in its plasmid library^23^. Among the 232 clonotypes with functional labels that met the input criterion, summed counts ranged from 6 to 1,262 cells, a 17.6-fold spread between the same percentiles (Fig. 4D). At a cutoff of two mean doublets, 170 of 232 calls agreed with TCRvdb. Among reference-negative pairs, the 25 that met the cutoff had more input cells than those below it (median 38 versus 15, adjusted P = 7.5 × 10⁻⁸). Among reference-positive pairs, the 37 missed by the screen had fewer input cells than those it detected (median 10 versus 24, adjusted P = 5.6 × 10⁻⁶). Since doublet formation depends on input cell frequency, more abundant receptors may accumulate contacts with non-cognate ligands, while rare receptors may never meet their own.

### Screening tissue-derived receptors identifies microbial and self-ligands on HLA-B*27:05

Single-cell sequencing of inflamed tissues frequently reveals expanded, disease-associated ‘orphan’ TCRs whose antigen specificities often remain unknown. In ankylosing spondylitis and acute anterior uveitis, previous studies identified a TRBV9 family that recognizes microbial and self peptides presented by HLA-B*27:05^4,12^. To test whether new receptors within and outside this family recognize microbial or self ligands on the same allotype, we selected 82 receptors from synovial fluid of three patients with ankylosing spondylitis and five ocular-fluid samples from four patients with acute anterior uveitis^41,42^. We combined these with 23 previously characterized receptors^4,12^ and six control receptors, for 111 designs in total (Fig. 5A,B). To limit the input skew observed in the viral benchmark, we synthesized receptor plasmids individually and pooled them in equal amounts. We assembled a panel of 100 peptides comprising 20 literature-derived peptides, 65 bacterial candidates and 15 human peptides from proteomic and immunopeptidomic datasets. The B*27:05 library also displayed 31 peptide sequences from the HLA-A*02:01 control pool (Fig. 5B).

**Figure 5.**
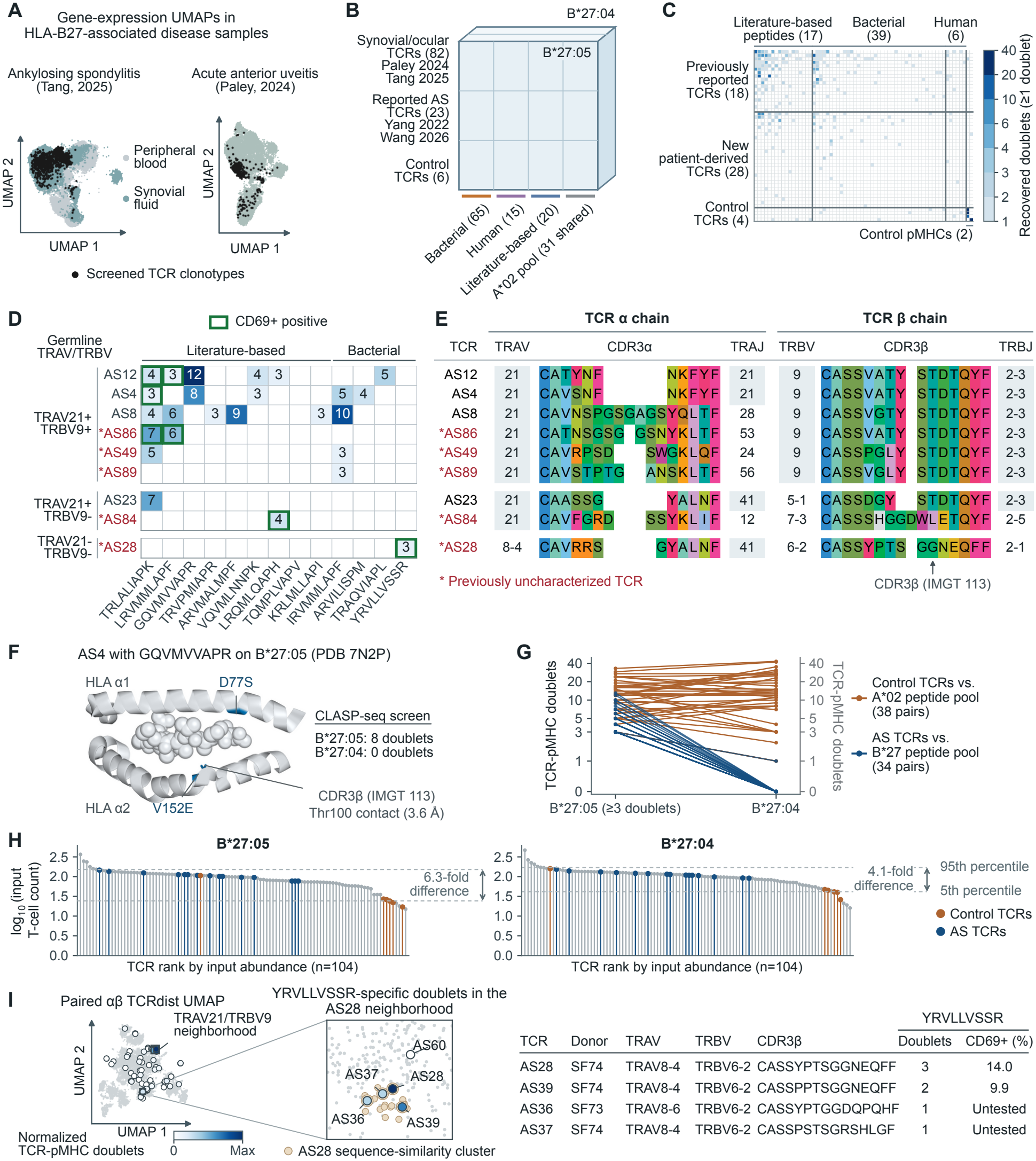
Peptide recognition by tissue-derived TCRs across HLA-B27 allotypes. (A) Gene-expression maps of blood and synovial fluid T cells in ankylosing spondylitis^41^ and aqueous humor in acute anterior uveitis^42^. Black marks cells carrying screened clonotypes. (B) Matched HLA-B*27:05 and HLA-B*27:04 library design, including 31 shared peptides from the A*02:01 control pool. (C) Recovery for 46 disease-library TCRs and 62 peptides, plus four control TCRs and two control ligands. White denotes zero recovery. (D) Doublet counts for nine TCRs. Blanks denote <3 doublets, dark green outlines mark CD69-positive pairs and asterisks mark previously uncharacterized TCRs. (E) Paired CDR3 sequences and V/J assignments for TCRs in D. (F) HLA Val152 contacts AS4 CDR3β Thr100 (IMGT Thr113) at 3.6 Å in the GQVMVVAPR-B*27:05 complex (PDB 7N2P). (G) Matched doublet counts across B*27:04 vs B*27:05 CLASP-seq runs for the same pairing, of disease-library (34) and control A*02:01 (38) pairs (for pairs with ≥3 doublets in the B*27:05 run). (H) Input ranks for 104 TCRs with >5 cells per screen. Blue marks the 15 disease TCRs in G and orange the controls. Dashed lines mark the 5th and 95th percentiles. (I) Paired-chain TCRdist map. Blue shows each TCR’s maximum recovery (overview, 0 to 13) or recovery with the RsgA peptide YRVLLVSSR (inset, 0 to 3). The table lists four AS28 cluster members.

We recovered doublets involving 46 disease-library receptors and 62 peptides on HLA-B*27:05 (Fig. 5C). We tested 26 pairs for CD69 induction. All seven selected TCR pairs with at least three doublets scored positive (weak to moderate activation; 9.2% to 24.0% CD69-positive cells). The 15 pairs scored negative had at most 2.5% CD69-positive cells. Two of six pairs with one or two doublets and two of 13 with zero also scored positive (Supplementary Fig. 5). The 34 pairs meeting that threshold included 15 receptors and 13 peptides. Five of the receptors were newly selected and four of the peptides were bacterial candidates (Fig. 5D,E). Twelve receptors used TRAV21 and TRBV9, two used TRAV21 with another β-chain V gene and one used neither. On the peptide side, 33 of the 34 pairs involved nonamers with proline at position 8, a feature present in 64 of the 92 nonamers in the input panel. The newly selected receptor AS86 yielded seven doublets with the human PRPF3 peptide TRLALIAPK and six with the bacterial YeiH peptide LRVMMLAPF. These peptides differ at six of nine positions and induced CD69 in 9.2% and 13.3% of AS86 cells, respectively. AS86, AS12 and AS4 shared the same CDR3β sequence but differed in CDR3α and in which ligands met the reporting threshold (Fig. 5D,E).

We tested the same TCR library against the same 100 disease-panel peptides presented by HLA-B*27:04, which differs from B*27:05 at three residues. All 104 retained TCRs met the input criterion in both screens. When we presented the same disease-panel peptides on HLA-B*27:04, recovery fell sharply. Of the 34 qualifying B*27:05 pairs, 33 yielded zero doublets and one yielded a single doublet. All 38 selected HLA-A*02:01 control pairs remained detectable (Fig. 5G). Moreover, receptor representation was more uniform in both HLA-B27 screens than in the viral benchmark. Input counts at the 95th and 5th percentiles differed 6.3-fold for B*27:05 and 4.1-fold for B*27:04, compared with 17.6-fold for the evaluable viral clonotypes (Figs. 4D and 5H). Therefore, receptor underrepresentation appears unlikely to explain the loss of recovery on B*27:04. Structural analyses suggest how the allotype change could affect recognition. AS4 yielded eight doublets with the human RNASEH2B peptide GQVMVVAPR on B*27:05 and zero on B*27:04. In the B*27:05 structure, HLA Val152 lies 3.6 Å from AS4 CDR3β Thr113 (IMGT numbering). Glutamate at this position in B*27:04 could alter that contact^4,43^ (Fig. 5F).

One recovered pair differed from the previously characterized pairs on both sides of the interface. AS28, a synovial receptor using TRAV8-4 and TRBV6-2, was one of two qualifying receptors more than 120 paired-chain TCRdist units from every previously characterized disease receptor in the panel. Its ligand, the Klebsiella pneumoniae RsgA peptide YRVLLVSSR, was the only qualifying peptide lacking proline at position 8. None of the previously characterized receptors in the panel was recovered with RsgA. AS28 yielded three doublets with RsgA, and the peptide induced CD69 in 14.0% of AS28 reporter cells (Fig. 5D,I).

Three synovial receptors clustered with AS28 by paired-chain TCRdist and accounted for all remaining RsgA recovery, but were below the three-doublet threshold (Fig. 5I). AS39, from the same donor as AS28, differed by one CDR3β residue and yielded two doublets and 9.9% CD69-positive cells. AS36 from a second donor and AS37 from the first each yielded one doublet. The four receptors recovered with RsgA therefore span two donors. The peptide induced CD69 in cells expressing AS28 or AS39, identifying a microbial ligand shared by two related synovial TCRs from the same donor outside the canonical TRAV21/TRBV9 family.

## Discussion

CLASP-seq compares many TCRs against a common ligand panel by recovering doublets formed between receptor-bearing and antigen-presenting cells in bulk culture. Each cell carries the sequence of its receptor or peptide-HLA ligand, so the two libraries can be prepared independently and reused in new combinations without producing a soluble multimer for each ligand. Crosslinking preserves contacts before the cells are sorted or partitioned. Droplet barcoding on a commercial single-cell instrument and targeted long-read sequencing then link both full-length TCR chains to the peptide and presenting HLA in each assigned doublet (Fig. 1).

Doublet recovery correlated with independently measured CD69 induction across 50 reference pairs and with reference affinity values across 14 pairs (Fig. 2). The viral benchmark showed why TCRAFT receptor abundance matters when interpreting these counts. Among reference-positive pairs, receptors missed by the screen were less abundant in the input than those recovered above threshold. Among reference-negative pairs, receptors recovered above threshold were more abundant (Fig. 4D). Receptor representation was more even in the tissue-derived library, for which we pooled receptor plasmids in equal amounts (Fig. 5H). These findings support balancing receptor inputs where possible and measuring their representation in each screen.

Comparing receptors on a common panel can reveal changes in peptide recognition after affinity enhancement. Replacing Ile7 with alanine in the MART-1 decamer eliminated detectable doublet recovery with MEL5, whereas its affinity-enhanced derivative A24B17 retained both doublet recovery and a strong CD69 response (Fig. 3). A24B17 makes more contacts with HLA α1 in the structure of the complex with the shared reference ligand and retains substantial peptide discrimination in solution^35,37^. The gain in contacts with HLA α1 suggests one way that affinity enhancement could allow interactions weakened by particular peptide substitutions to remain above the threshold for cellular activation. Screening an engineered receptor alongside its natural parent can identify which peptide substitutions it tolerates and which alternative ligands warrant testing on cells that naturally present them.

The choice of receptors included in a screen also shapes which specificities it can reveal. Previous studies identified a recurrent TRAV21/TRBV9 family that recognizes microbial and self peptides in HLA-B27-associated disease^4,12^. Risch et al. broadened the CDR3β motif associated with recognition of the bacterial peptide YeiH and several self peptides^44^. Screening synovial TCRs beyond this family identified a *Klebsiella pneumoniae* RsgA peptide that induced CD69 in reporters expressing AS28 or AS39, two related TRAV8-4/TRBV6-2 receptors from the same donor (Fig. 5D,I). A screen restricted to TRBV9-positive cells would have missed this response. Because the encoded ligands bypass endogenous antigen processing, natural presentation of the RsgA peptide in affected tissue remains an open question.

Independent libraries also allow the presenting HLA to vary while the TCRs and peptides are held constant. All 34 disease-library pairs that met the three-doublet threshold on HLA-B*27:05 fell below it on HLA-B*27:04. The same receptors were represented in both inputs, and the selected HLA-A*02:01 control pairs remained detectable (Fig. 5G,H). In the AS4 structure, Asp77 contacts peptide Arg9, while Val152 contacts both peptide Ala7 and CDR3β Thr113^4,43^. These positions suggest how the D77S and V152E substitutions in B*27:04 could alter the peptide-HLA surface engaged by the receptor. At the same time, differences in peptide presentation could also contribute to reduced recovery across the panel. Measuring surface abundance of the same peptide-HLA complexes on both allotypes would help resolve the contributions of these mechanisms. Furthermore, we note that the engineered peptide-HLA complexes bypass endogenous antigen processing. Recognition in CD8-expressing reporter cells leaves open whether the peptide is naturally presented in affected tissue or elicits the same response in primary T cells.

Full-length paired sequences preserve distinctions among receptors that share a CDR3β sequence. AS4, AS12 and AS86 have identical CDR3β sequences but differ in CDR3α and in which ligands met the reporting threshold (Fig. 5D,E). For a given peptide and HLA, a model using CDR3β as its only receptor input would represent all three identically. Linking all six CDRs to the peptide and presenting HLA on a common ligand panel provides valuable training and test data for models that distinguish receptors sharing a primary target and rank the alternative ligands each recognizes^45–47^.

## Methods

### Cell culture

HEK293FT (Invitrogen #R70007), K562 (ATCC #CCL-243), CD8+ TCR KO NFAT: Luciferase Jurkat (BPS Bioscience #78757), and our derivative FAS KO, TCR KO Jurkat cell lines were all cultured at 37°C and in 5% CO2, and passaged according to ATCC guidelines for each respective cell type. K562 were cultured in IMDM (Gibco #12440053) with 10% premium fetal bovine serum (FBS) (Gibco #A5670701) and 1x (100U/mL) penicillin/streptomycin (Gibco #15140163). Jurkat were cultured in RPMI 1640 Medium, ATCC modification (Gibco #11875093) with 10% FBS and 1x pen/strep. HEK293FT were cultured in DMEM, high glucose, pyruvate (Gibco #11995065) with 10% FBS, 1x pen/strep, 1x MEM Non-Essential Amino Acids Solution (100X) (Gibco #11140050) and 1x GlutaMAX™ Supplement (100X) (Gibco #35050079).

### Cell lines and library construction

We expressed paired TCR α and β chains in CD8-positive, FAS-knockout Jurkat cells lacking endogenous TCR expression. Each expression cassette encoded TCRβ and TCRα separated by a P2A sequence. The original reference constructs used TRBC1*01. The TCRAFT-derived constructs used TRBC2*01 and V-gene-specific signal peptides. The six shared reference receptors were MEL5, A24B17 (α24β17), DMF5, DMF4, JM22 and PK1 (TCR 9d). For the two viral epitope screens, we used TCRAFT to assemble full-length β-P2A-α cassettes from oligonucleotides encoding paired CDR3 sequences and fragments corresponding to the assigned V genes^23^. For the HLA-B27 screens, complete receptor plasmids were synthesized individually using Twist Biosciences’ Clonal Gene service to synthesize and insert TCR sequences into the TCRAFT-derived backbone, pooled in equal proportions, sub-cloned into Top10 electrocompetent bacteria, miniprepped (Qiagen #12143) and resequenced to assess representation.

K562 cells stably expressed a membrane-anchored single-chain trimer in which flexible linkers joined the peptide, β2-microglobulin and HLA class I heavy chain. The cassette included a common signal peptide, the Y84C substitution in the HLA heavy chain and a GFP marker separated from the trimer by T2A. Peptide inserts were synthesized as pools, or individually, by IDT, as ∼85-90 bp oligos containing ∼17bp of sequence homology to their insert location. They were PCR-duplexed and column cleaned (QIAquick PCR Purification Kit #28104) and cloned into BamHI-double-digested allotype-specific acceptor plasmid backbones for HLA-A*02:01, C*08:02, B*27:05 or B*27:04, using NEB’s NEBuilder® HiFi DNA Assembly Master Mix for homology-based cloning (#E2621S). The Jurkat and K562 libraries were generated independently from pooled plasmids by low-multiplicity transduction (approximately 0.15 functional infectious units per cell). We selected Jurkat cells with puromycin and sorted GFP-positive K562 cells.

### Conjugate formation and sorting

Before coculture, we reserved aliquots of each cell library for input sequencing. Jurkat cells were labeled with 100 nM CellTrace Violet for 20 min at 37°C and quenched in complete medium. For each screen, 1 × 10⁶ labeled Jurkat cells and 1 × 10⁶ GFP-positive K562 cells were mixed in 0.5 ml of a 1:1 mixture of their culture media in a 24-well plate. Cocultures were incubated for 2 h at 37°C, with cycles of 30 s of orbital shaking at 130 rpm followed by 30 min at rest. K562 populations displaying different HLA allotypes were pooled before coculture.

We washed cocultures twice in PBS and incubated them with 5 mM bis(sulfosuccinimidyl) suberate (BS3, 11.4-Å spacer) for 30 min, followed by a 10-min glycine quench. The crosslinking control in Fig. 1B compared untreated cells with cells treated for 20 min. In that experiment, DMF5, PK1 or TCR-knockout Jurkat cells were mixed with K562 cells bearing the 35-peptide HLA-A*02:01 library.

Samples were resuspended in HBSS with 2% fetal bovine serum, filtered and sorted on a Sony MA900 with a 130-µm chip. Unlabeled cells and each fluorescent population alone established the gates. Forward and side scatter excluded debris. We collected CellTrace Violet-positive, GFP-positive events and used forward-scatter height versus area to assess doublets. Conjugates were collected without a viability stain, held on ice and transferred to droplet partitioning.

### Droplet barcoding and targeted sequencing

Each screen occupied three channels of a Chromium GEM-X Single Cell 3′ v4 kit (10x Genomics, user guide CG000731, revision B). One channel received sorted conjugates, one the Jurkat input and one the K562 input. The conjugate channel targeted 20,000 conjugates when the sort yielded sufficient material. Both construct transcripts contained the reverse complement of 10x Capture Sequence 1 at the 3′ end and an encoded template-switch oligonucleotide priming site at the 5′ end. Bead-bound Capture Sequence 1 introduced a droplet barcode and unique molecular identifier (UMI) during reverse transcription. We omitted the kit’s soluble template-switch oligonucleotide.

The first PCR amplified both constructs with KOD Xtreme Hot Start polymerase, CZP47 (5′-AAGCAGTGGTATCAACGCAGAG-3′) and CZP48 (5′-GCAGCGTCAGATGTGTATAAGAGACAG-3′), using 11 cycles with annealing at 52°C. After SPRIselect cleanup, target-specific PCR generated four indexed products from the three channels. Input and conjugate TCR products used the nested forward primer CZP32UNI (5′-TCAACGCAGAGTACGCGG-3′). Conjugate and input peptide-HLA products used CZP31.0 (5′-ATGGCGACGGGTTCAAGAACT-3′). Each reverse primer carried a 5′ GCTTCC sequence, a 10-nucleotide sample index and the CZP48 sequence. TCRAFT-derived products were size-selected at 1.6 to 2.2 kb to remove a shorter incomplete assembly product. TapeStation measurements of concentration and fragment length were used to pool input TCR, conjugate TCR, conjugate peptide-HLA and input peptide-HLA amplicons in molar proportions of 10%, 40%, 40% and 10%, respectively. Libraries were prepared with the Oxford Nanopore V14 ligation kit (SQK-LSK114) and sequenced on a MinION.

### Read assignment and doublet counts

Nanopore signals were basecalled with Dorado v1.1.1 in super-accuracy mode. Reads with a mean quality score of at least 9 were retained without adapter trimming. Cutadapt identified sample indexes in either read orientation. Minimap2 v2.30 aligned reads to the TCR scaffold or to the HLA references for the screen (map-ont preset, k-mer size 8, window size 5, end bonus 20, secondary alignments disabled). Primary alignments were used to extract the 16-nucleotide cell barcode and 12-nucleotide UMI. The reverse-complemented cell barcode was required to match the 10x GEM-X v4 barcode list (3M-3pgex-may-2023).

We identified the peptide from its coding sequence and the HLA from the same read. Candidate peptide assignments were compared with the expected library sequences by edit distance. TCRs were matched to the input constructs using unique kmers from paired CDR3α and CDR3β sequences and V/J assignments for both chains. UMIs were deduplicated by Hamming-distance clustering and the dominant receptor and ligand assignments were determined separately for each cell barcode. A conjugate-channel barcode assigned to both a TCR and a peptide-HLA contributed one count to that pair. Input counts were the number of assigned input cells per library member. Each of the four screen count matrices retained receptors represented by more than five Jurkat cells in that run’s input. The recovery values in Figs. 1 to 5 are doublet counts or their means across eligible screens.

### Reference panels and binding measurements

The reference grid comprised six TCRs and 13 peptide-HLA ligands. We calculated the arithmetic mean for each pair over screens in which that pair was represented. Fourteen pairs were measured in two screens, 28 in three and 36 in four. A reported zero contributed to the mean. A missing screen entry was excluded. The 15-peptide MART-1 panel comprised the native nonamer AAGIGILTV, the anchor-modified decamer ELAGIGILTV, nine single-alanine substitutions of the decamer, three sequence-divergent ligands and the low-affinity DMF5 ligand ALGIGILTV. For Fig. 3E, the broader control panel comprised 107 peptide-HLA combinations from 37 control peptide sequences. Of these, 37 were on A*02:01, 36 on C*08:02, 31 on B*27:05 and three on B*27:04. Within each TCR, we ranked these ligands by descending mean recovery, breaking ties by maximum recovery, number of reporting screens and peptide-HLA identifier.

For Fig. 2D, we matched reference affinity values to receptor, peptide and HLA identity^32,33,35–37,48,49^. The PK1 nonamer measurement was for TCR9d bound to GADGVGKSA-HLA-C*08:02^33^. We calculated Spearman’s ρ using the plotted *K*_D_ values and mean doublet counts for all 14 pairs. We enumerated all 5,760 permutations of doublet counts within TCRs and calculated the two-sided P value as twice the smaller tail probability.

### CD69 induction

For control as well as A24B17 and MART-1 validation, we challenged established stable single-TCR-expressing Jurkat lines with K562 cells nucleofected with the corresponding peptide-HLA plasmid. For AS and TCRvdb (peptides YLQ, GLC) testing including AS28, AS39 and AS86, we nucleofected both populations (Jurkat nucleofected with a TCR expression plasmid). For these assays, we combined cells from one Jurkat nucleofection well with cells from two K562 nucleofection wells. Plasmids used for these tests were the same as those generated for corresponding CLASP-seq runs. Transient expression used a Lonza 4D-Nucleofector X with the SE kit (Lonza #V4XC1024, Lonza #V4XC1032) and program CL-120 for Jurkat cells and the SF kit (Lonza #V4XC2032, Lonza #V4XC2024) and program FF-120 for K562 cells. We allowed 48 h of recovery before labeling Jurkat cells with 200 nM CellTrace Violet and K562 cells with 200 nM CellTrace Far Red. The two populations were cocultured at a total density of 1 × 10⁶ cells/ml for 16 to 18 h at 37°C and 5% CO₂ in a mix of complete Jurkat and complete K562 media.

Cells were stained with Zombie Yellow viability dye (BioLegend #423103) at a 1:300-1:500 dilution in 1x PBS for 20 minutes then quenched with complete media for 5 minutes at 37°C. Cells were then stained with PE-Cy7-conjugated anti-human CD69 (clone FN50) at ∼3 µL per 1 million cells in 100 µL FACS Buffer (2% fetal bovine serum and 2 mM EDTA in 1x PBS), and analyzed on the Sony MA900 cytometer with unstained controls, single-color controls, and CellTrace Violet stained non-nucleofected Jurkats cocultured with CellTrace Far Red (Invitrogen #C34564) stained non-nucleofected K562 cells overnight, for assessment of background CD69 activation levels. In FlowJo v11, scatter, viability and CellTrace Violet (Invitrogen #C34557) gates identified live singlet Jurkat cells. The activation readout was the percentage of this population positive for CD69 (Supplementary Fig. 2). For Figs. 2B and 3C, we used the most recent numeric result for each pair tested in the established TCR line and nucleofected APC format. Individual assays supplied the positive or negative calls for the viral epitope follow-up and the 26 disease-panel pairs. Across multiple runs of nucleofected pHLA with TCR cell line, background signal from controls varied from 0.5-9%, and positive signal from 10%-98%. CD69 response strength was classified relative to background and control interactions within each experimental set, accounting for differences between established TCR cell lines and transient TCR expression. Among the disease-panel pairs (nucleofection of cells on both sides), CD69 positivity ranged from 8.5% to 26.25% for the 11 assays called positive and from 1.5% to 2.45% for the 15 called negative. The same-run control lacking introduced TCR and peptide-HLA yielded 0.86% CD69-positive cells in the AS28, AS39 and AS86 validation series. For the TCRvdb follow-up, we selected six receptors, including A24B17, that averaged at least two doublets with YLQPRTFLL and GLCTLVAML peptides. We measured CD69 induction for each receptor with YLQPRTFLL and GLCTLVAML separately.

### Dextramer staining

For a subset of control panel interactions, we also assessed peptide binding using Immudex pMHC I dextramers. 2.5 µL of ELAGIGILTV-pMHC I-APC (Immudex #WB02162) or GILGFVFTL-pMHC I-APC (Immudex #WB02161) was used to stain 100,000 cells from each TCR-expressing cell line in the control panel, in 50 µL FACS Buffer, for 25 min at room temperature. Following three washes with FACS buffer, 7.5 µL NucBlue Live ReadyProbes™ Reagent (Hoechst 33342) (Invitrogen #R37605) was added to each sample in 250 µL FACS buffer. Samples were analyzed on the Sony MA900 cytometer with unstained controls, single-color controls, and analyzed in FlowJo v11 as above. Fractions of dextramer-positive cells were gated based on a stained TCR KO Jurkat sample (Supplementary Fig. 3).

### Viral epitope specificity benchmark

We screened the YLQPRTFLL- and GLCTLVAML-associated TCR libraries against both peptides on HLA-A*02:01. In each screen, a clonotype was eligible if it had more than five assigned Jurkat cells in the corresponding input. This retained 165 of 286 observed clonotypes in the first screen and 115 of 259 in the second. An eligible receptor with no recovered doublets for a represented ligand received a count of zero. We matched paired CDR3α and CDR3β amino acid sequences, peptide and HLA-A*02:01 to the full TCRvdb publication release, retaining pairs with a positive or negative functional label^13^. The YLQPRTFLL set contained 59 reference-positive and 104 reference-negative pairs. The GLCTLVAML set contained 36 reference-positive and 33 reference-negative pairs. Three pairs for each peptide qualified in both screens and received their two-screen mean. Each of the other 226 pairs contributed its count from one eligible screen. For each epitope, we estimated the 95% confidence interval for the AUROC from the 2.5th and 97.5th percentiles of 4,000 bootstrap samples of receptor-peptide pairs drawn with replacement. For the concordance analysis, a mean of at least two doublets defined a positive screen call. We summed input cell counts for each receptor across both preselection samples and ranked the 232 evaluable clonotypes (Fig. 4D) and all 529 observed clonotypes, including controls (Fig. 4E), separately. We summed within-epitope Mann-Whitney rank statistics using midranks for ties. Exact one-sided permutation tests preserved group sizes within each epitope and tested for higher input abundance among false positives and lower abundance among false negatives. We applied Holm adjustment across the two comparisons.

### Selection of tissue-derived receptors and HLA-B27 peptides

We selected 56 paired receptors from synovial fluid of three patients with ankylosing spondylitis (Tang et al., GSE288581) and 26 from five ocular-fluid samples from four patients with acute anterior uveitis (Paley et al.). One patient contributed two ocular samples^41,42^. Receptors were selected from the published single-cell data using tissue and matched blood repertoires. Screening also included 23 previously characterized disease-associated receptors and six reference receptors. Fig. 5A uses the precomputed gene-expression embeddings from the two cohorts. Cells carrying a screened receptor were identified by matching the paired CDR3α and CDR3β sequences.

Receptor selection used seven criteria. Sequence-sharing groups comprised clonotypes enriched in tissue relative to matched blood with an identical CDR3β (nine designs), an identical CDR3α (11) or CDR3β sequences within one amino acid edit (18) across tissue samples, with at least two cells per sample. We also selected clonotypes present in more than 2% of tissue T cells with more than 70% of their cells in a cytotoxic transcriptional cluster (13), or in more than 4% of tissue T cells with enrichment over blood and at least four tissue cells (six). Eleven designs came from a cross-patient, TRBV9-rich TCRdist cluster. Fourteen came from tissue-enriched groups of CDR3β sequences within one edit that together accounted for more than nine tissue cells and included cells in a cytotoxic cluster.

The 100-peptide disease panel contained 65 bacterial candidates, 15 human candidates and 20 literature-derived peptides. We tiled proteins from Klebsiella, Chlamydia, Salmonella, Shigella and Yersinia and selected nonamers with a predicted HLA-B*27:05 binding percentile rank below 0.5 in MixMHCpred^50^ and a summed score above 6.6 across position weight matrices derived from published disease-associated TCR recognition profiles^4,12^. Nine human nonamers or decamers came from proteins detected by synovial-fluid proteomics and had a predicted binding percentile rank below 1^51,52^. Six additional nonamers or decamers came from the Sanz-Bravo HLA-B*27:05 immunopeptidomics dataset^53^. Peptides were enriched in cells bearing an ankylosing spondylitis-associated ERAP1 variant and selected for a positive summed matrix score. Seventeen literature-derived peptides came from prior disease-TCR studies^4,12^ and three from StriMap^54^. The Klebsiella pneumoniae RsgA peptide YRVLLVSSR matched UniProt W1DJ19.

### Matched HLA screens and tissue repertoire analysis

The B*27:05 and B*27:04 screens used the same TCR library and the same 100 disease-panel peptide designs, with the presenting HLA changed. Both HLA-B27 libraries included 31 sequences from the A*02:01 control peptide pool. The B*27:04 input contained four additional control sequences. Of the 111 TCR designs, 104 had more than five assigned input Jurkat cells in each run. For the 98 retained disease-library receptors, each allotype defined 9,800 candidate pairs. We reported disease pairs with at least three doublets in the B*27:05 screen as hits. Fig. 5C includes disease receptors and peptides with any recovery. Figs. 5D and 5E show the newly selected receptors reaching the threshold, qualifying receptors outside the recurrent TRAV21/TRBV9 group and three characterized members of that group (AS12, AS4 and AS8).

For Fig. 5G, we retained all 34 disease pairs and 38 A*02:01 control pairs with at least three doublets in the B*27:05 run and read their corresponding counts in the B*27:04 run. For 14 disease pairs, the peptide was present in the B*27:04 input and had no column in the recovered output. These pairs received a count of zero. Fig. 5H ranks the same 104 receptors by input abundance in each run. We calculated the input share of the 15 receptors with qualifying disease pairs by dividing their summed input counts by the total for all 104 receptors in that run.

For Fig. 5I, we calculated paired-chain TCRdist^6^ across 13,560 donor-clonotype observations from synovial fluid in the Deschler and Tang cohorts and aqueous humor in the Paley cohort ^41,42,55^. The Deschler samples were typed B*27:05. The Paley samples were B27-positive and the Tang subset had no recorded HLA subtype. Each tissue clonotype contributed one observation per donor regardless of clone size. We added 44 screened receptors absent from these observations. We used tcrdist3 with human germline genes and summed the α- and β-chain distances computed from V-gene assignments and CDR3 sequences. UMAP used the precomputed distances, 15 neighbors, minimum distance 0.2 and random seed 42. The AS28 cluster was defined by single linkage at a distance of at most 90 TCRdist units in the original paired-chain distance matrix.

### Analysis of TCR and peptide-HLA structures

We compared the deposited structures of MEL5 (PDB 3HG1), A24B17 (4JFF), DMF5 (3QDG) and DMF4 (3QDM) bound to ELAGIGILTV-HLA-A*02:01^32,35,37^. We used protein ATOM records from model 1, excluded hydrogen and deuterium and retained the first coordinate listed for each atom where alternate coordinates occurred. Each TCR heavy atom in chains D or E within 4.5 Å of a heavy atom in the HLA heavy chain (A) or peptide (C) counted as one atom pair. HLA residues 1 to 90 were assigned to α1 and 91 to 180 to α2. The HLA contact fraction was the number of TCR-HLA contacts divided by the total number of TCR-HLA and TCR-peptide contacts. Contacts were assigned to CDR1, CDR2 and CDR3 at IMGT positions 27 to 38, 56 to 65 and 105 to 117, respectively. The sequence alignment in Fig. 3A includes flanking IMGT residues 104 and 118.

For the AS4 complex we measured the shortest heavy-atom distance between the specified residues in AS4.3 bound to GQVMVVAPR-HLA-B*27:05 (PDB 7N2P)^4^. CDR3β Thr100 in the deposited structure corresponds to IMGT Thr113. The mature B*27:05 and B*27:04 sequences differ at D77S, V152E and A211G^43^. In the B*27:05 structure, the closest contacts from HLA Asp77 to peptide Arg9 and from Val152 to peptide Ala7 measured 2.6 and 3.9 Å, respectively.

## Data availability

The CLASP-seq count matrices are available in the CLASP-seq GitHub repository.

## Code availability

The code used to process CLASP-seq sequencing reads and count doublets is available in the CLASP-seq GitHub repository.

## Acknowledgements

We thank Ben Lai, Kyle Hippe and Jeffrey Ouyang-Zhang for helpful discussions. A.A.K. is supported by NIH award DP2AI177884, a Breakthrough T1D/LRA/NMSS Common Mechanisms of Autoimmunity Insight Award (1-SRA-2025-1755-A-N) and a Chan Zuckerberg Investigator Award. We gratefully acknowledge the Jen-Hsun and Lori Huang Foundation for providing a computational grant used for this study.

