## Supplementary Information for "CLASP-seq combinatorially profiles TCR cross-reactivity to peptide-HLA ligands at scale"

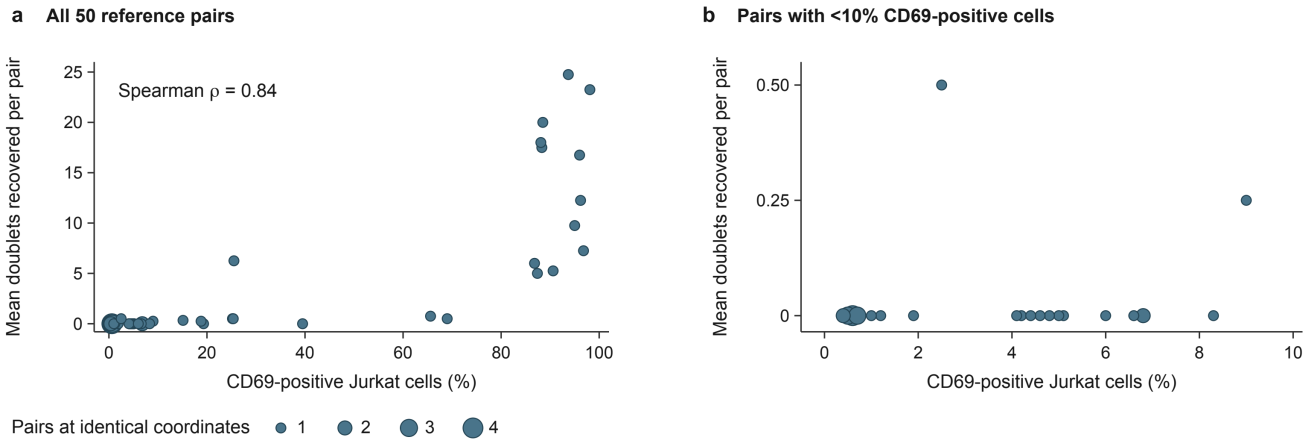


**Supplementary Figure 1. CLASP-seq doublet recovery and CD69 induction across reference pairs.**

**a,** CD69 induction was measured after 16 to 18 h of pairwise coculture. The doublet count for each pair was averaged across the two to four screens in which it was represented. Point area indicates the number of pairs at identical coordinates. **b,** Detail of the 29 reference pairs with fewer than 10% CD69-positive cells.

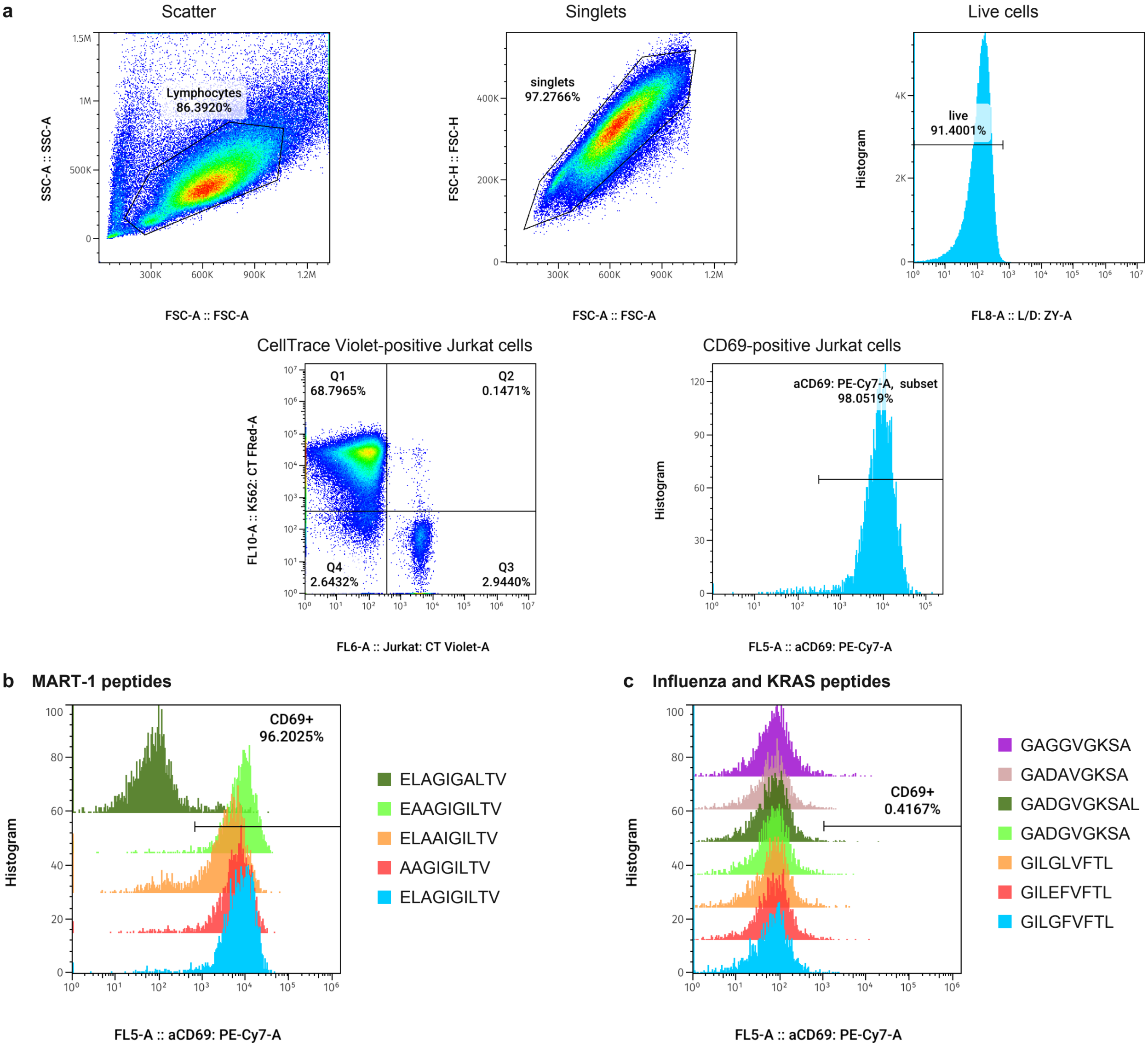


**Supplementary Figure 2. CD69 gating and activation in reference TCR cell lines.**

**a,** Representative gates from scatter and singlet selection through live CellTrace Violet-positive Jurkat cells (Q3) and CD69 positivity. **b,c,** CD69 staining of DMF5-expressing Jurkat cells. The keys follow the traces from top to bottom. Gate percentages refer to the cyan trace. Fig. 2C groups reference pairs as negative (background, $n = 29$), weak (above background but <10%, $n = 0$), moderate (10 to <80%, $n = 9$) or strong (≥80%, $n = 12$).

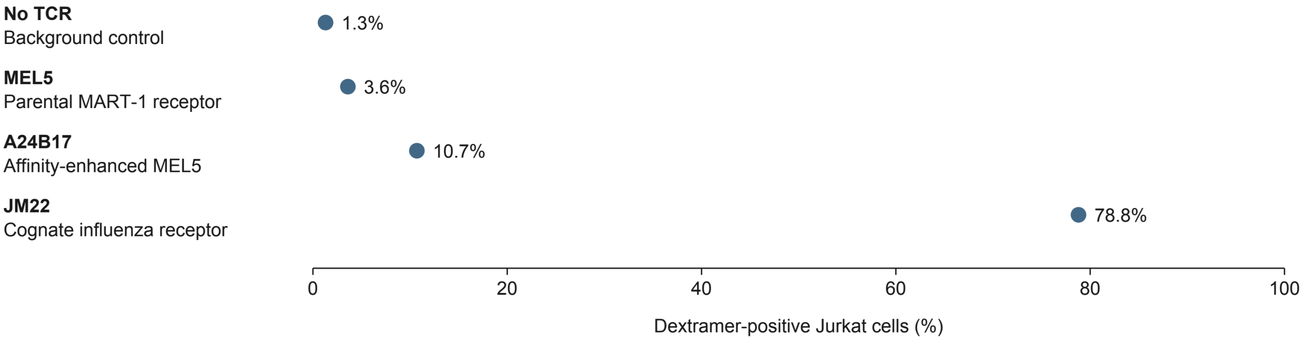


**Supplementary Figure 3. Influenza dextramer staining of MEL5 and A24B17.**

Jurkat cells were stained with the GILGFVFTL/HLA-A*02:01 dextramer. The stained no-TCR line defined the positivity gate, and JM22 served as the cognate control. Each point shows one measurement from the same experiment.

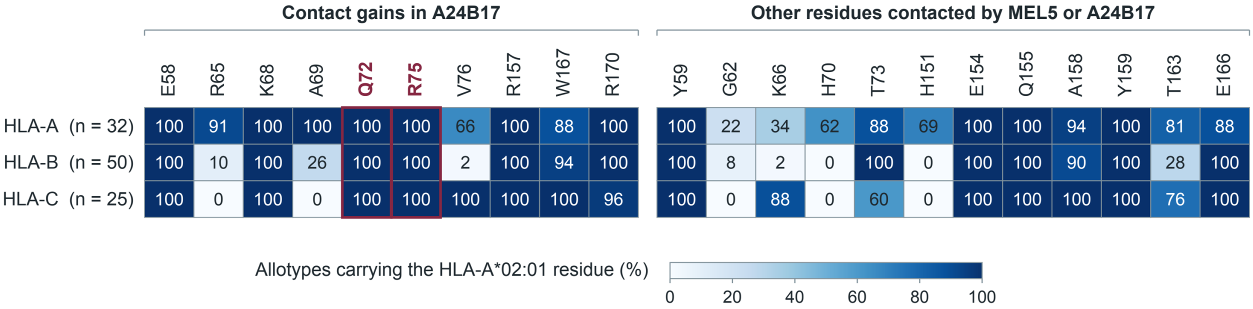

| | Contact gains in A24B17 | | | | | | | | | | Other residues contacted by MEL5 or A24B17 | | | | | | | | | | | |
|---|---|---|---|---|---|---|---|---|---|---|---|---|---|---|---|---|---|---|---|---|---|---|
| | E58 | R65 | K68 | A69 | **Q72** | **R75** | V76 | R157 | W167 | R170 | Y59 | G62 | K66 | H70 | T73 | H151 | E154 | Q155 | A158 | Y159 | T163 | E166 |
| HLA-A (n = 32) | 100 | 91 | 100 | 100 | 100 | 100 | 66 | 100 | 88 | 100 | 100 | 22 | 34 | 62 | 88 | 69 | 100 | 100 | 94 | 100 | 81 | 88 |
| HLA-B (n = 50) | 100 | 10 | 100 | 26 | 100 | 100 | 2 | 100 | 94 | 100 | 100 | 8 | 2 | 0 | 100 | 0 | 100 | 100 | 90 | 100 | 28 | 100 |
| HLA-C (n = 25) | 100 | 0 | 100 | 0 | 100 | 100 | 100 | 100 | 100 | 96 | 100 | 0 | 88 | 0 | 60 | 0 | 100 | 100 | 100 | 100 | 76 | 100 |



**Supplementary Figure 4. Conservation of HLA residues contacted by MEL5 or A24B17.**

Cell values give the percentage of allotypes carrying the HLA-A*02:01 residue at each position (mature HLA numbering). Common two-field allotypes exceeded 1% frequency in at least one of four US populations in the 2006 National Marrow Donor Program dataset. HLA sequences are from IPD-IMGT/HLA release 3.66.0. Contact gains in A24B17 relative to MEL5 required increases in at least two of three measures, with thresholds of five additional atom pairs within 4.5 Å, three additional atom pairs within 4.0 Å and 15 $Å^2$ of additional buried surface area. Boxed positions mark the largest gains in atom-pair contacts at 4.5 Å (Fig. 3G). Gln72 and Arg75 were conserved in all 107 allotypes.

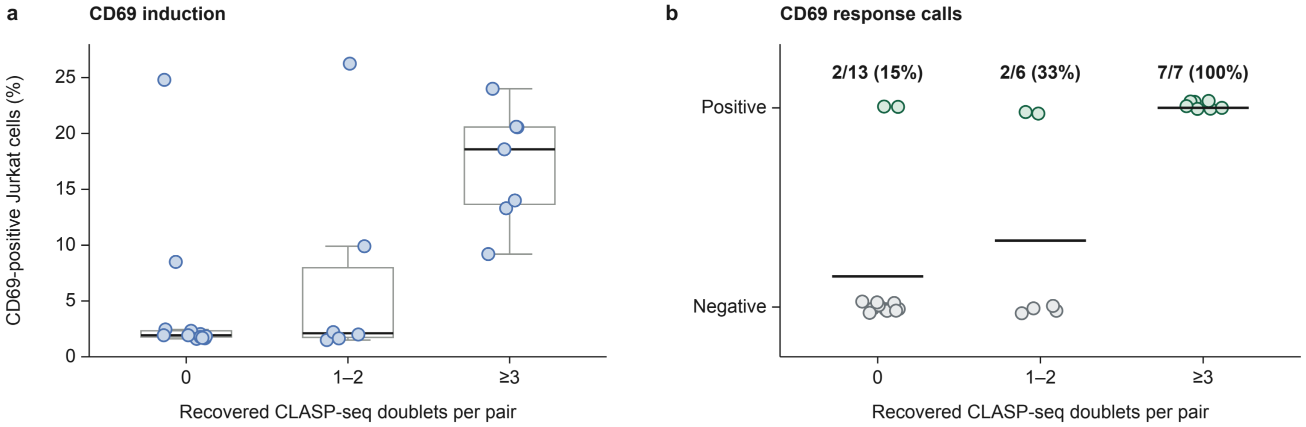


**Supplementary Figure 5. CD69 validation of HLA-B*27:05 receptor-peptide pairs.**

**a,** Each point shows CD69 induction for one receptor-peptide pair. Boxes span the 25th to 75th percentiles, center lines mark medians and whiskers extend to the most extreme observations within 1.5 times the interquartile range. **b,** Points show the independent CD69 response calls for the same 26 pairs. Bars and fractions show the proportion of tested pairs that scored positive in each doublet group.
